# Remote Mild Traumatic Brain Injury and Preliminary Findings of Neurodegenerative Biomarkers and Proteomics in MCI

**DOI:** 10.64898/2026.12.17.774912

**Authors:** Christian LoBue, Barbara E. Stopschinski, Andrew Lemoff, Peter M. Douglas, Tiffany Grezmak, Stephanie Neaves, Nancy Monson, John Hart, C. Munro Cullum, Hsueh-Sheng Chiang, Doug Galasko, Chris Giza, Peifeng Ruan

## Abstract

Whether mild traumatic brain injury (mTBI) increases risk for cognitive decline remains unresolved. Here we explore if cerebrospinal fluid-derived markers of Alzheimer’s disease, traditional neuro-injury/-inflammation, and proteomics may differ between participants having amnestic mild cognitive impairment (aMCI) with (n=19) and without (n=15) remote mTBI. Remote mTBI was not associated with abnormalities of Alzheimer’s or other traditional markers in the aMCI stage. In the proteomic analysis, 8 proteins showed modest associations with mTBI history, but none met the false discovery rate (FDR) threshold of 0.05. Human Leukocyte Antigen-C protein was increased in the mTBI+ group (OR = 3.25, *p* = 0.022) while several proteins were decreased (ORs = 0.07 - 0.38, *p* = 0.018 - 0.049) when uncorrected for multiple comparisons.While enrichment analyses indicated a possible alteration in immune-related pathways among the remote mTBI sample (normalized enrichment score = −2.87, q = 2.7 × 10^−9^), findings represent a discovery-driven step to generate hypotheses to open avenues for further investigation. Future research with large samples will need to test if immunological dysregulation may be altered in some with remote mTBI, possibly representing a pathway for cognitive decline.

---

In all severities of traumatic brain injury (TBI), axonal tracts can stretch and tear, causing cellular functions to become dysregulated.^1^ During the acute and subacute time course of TBI, markers of neuronal, axonal, and astrocytic damage, as well as immune reactions, have all been found to be increased compared to non-injured controls in preclinical studies with mice and clinical studies with humans.^2–8^ These biological changes occur in both mild TBI (mTBI) and more severe injuries and may predispose some to adverse effects in aging. TBI has repeatedly been found to increase risk for neurodegenerative disorders and relate to an earlier onset, involving Alzheimer’s disease, frontotemporal dementia, and the earliest clinical stage of dementia ꟷ mild cognitive impairment (MCI).^9,10^ TBI as a risk factor for cognitive decline remains poorly understood, and compelling data are still lacking to determine whether mTBI may have consequences in aging. Only ∼10-15% of adults with any prior TBI (including severe injuries) experience later cognitive decline,^9,10^ suggesting a subset of individuals seem vulnerable while the majority may possess resilience. Why this occurs is unknown and identifying how TBI serves as a risk factor may be critical in discovering components that create a vulnerability as well as protection.

With various biological processes implicated in the development of neurodegenerative disorders, different risk factors may be associated with distinctive pathways.^11,12^ Alterations in lipid metabolism, mitochondrial processes, immune response, and protein homeostasis have all shown signs of being upregulated/downregulated in individuals with cognitive impairment.^12–15^ One possibility is TBI, and perhaps mTBI, might modify one or more biological processes in some individuals, inciting an alteration of a key function(s) that has a persistent effect over time. If so, such a cascade might promote an aggregation of neurodegenerative pathophysiology downstream from injury, contributing to the onset of cognitive decline later-in-life. This theory pieces together prior work, as brain-derived amyloid and tau measurements from positron emission topography (PET) have generally not been found to differ between cognitively normal older adults with or without a history of TBI (mild and/or more severe). Not all PET amyloid and tau studies with cognitively normal adults have been negative, but the few PET studies performed in cognitively impaired cohorts show a more consistent signal.^16,17^ Older adults with a distant TBI (any severity) manifested cognitive impairment (MCI/dementia) earlier than those without a prior TBI and also had higher amyloid and tau aggregation within frontal and/or temporal cortical regions in these studies. This may suggest that TBI-related aggregation of neurodegenerative pathophysiology is most evident near the onset of cognitive impairment, whereas the biological cascade that eventually promotes the aggregation might be detected earlier. Given only a small subset of adults with prior TBI seem vulnerable however, it is also plausible that any TBI-related aggregation of pathophysiology could be undetectable within the larger TBI population that might possess resilience, making it difficult to find a signal in studies when cognitive impairment is absent.

The MCI stage therefore could provide an optimal window for evaluating theoretical models of how TBI might relate to the accumulation of neurodegenerative pathology. This is because pathophysiological changes have been reported to plateau during the neurodegenerative course after progression to dementia,^18,19^ potentially fading the likelihood of identifying TBI-associated effects. The aim of this study was to serve as a preliminary investigation and examine if a panel of neurodegeneration-related biomarkers within cerebrospinal fluid (CSF) may be altered at the MCI stage based on a history of mTBI. While gaining this insight would be a valuable step, it would not inform which biological process might relate to a potential increase in pathophysiology though, nor identify a link between mTBI and cognitive decline if the pathway involves nontraditional biomarkers. As such, proteomic profiling was also performed to explore a wide range of biological processes and form hypotheses about potential pathways that might link mTBI to being a risk factor for cognitive decline.

## Results

Clinical, medical, and sociodemographic characteristics for the sample are provided in Table 1. There were 34 patients with aMCI that completed the lumbar puncture and had CSF assessed. Nineteen reported a history of mTBI (n=19) during their lifetime and 15 reported no history of mTBI based on VA/DOD criteria.^20^ Timing since aMCI diagnosis was similar between groups and approximately 2 years prior to study enrollment. However, the age for onset of memory symptoms and the diagnosis of aMCI were approximately 3 years earlier on average for mTBI+ participants, albeit not reaching statistical significance (*p* = 0.24). Education level, race/ethnicity, medical history, premorbid cognitive functioning, and neuropsychological abilities (Table 2) were all similar between mTBI+ and mTBI- groups, but not surprisingly, there was a higher percentage of females in the mTBI- group and more exposure to repeated head impacts (i.e., playing a contact sport) in the mTBI+ group. Among the mTBI+ group only, the majority of participants (73.7%) reported multiple mTBIs (52.7% had 2-3) and experiencing at least one injury causing brief loss of consciousness (78.9%). All mTBI+ participants recovered within months of injury, with no persistent symptoms occurring, and they were on average 39.1 years out from the last mTBI (range = 10-77; SD = 22.9).

**Table 1.** Summary of Group Characteristics.

|  | **mTBI- (n = 15)** | **mTBI+ (n = 19)** | ***P* value** |
|---|---|---|---|
| **MCI Characteristics** |  |  |  |
| Age of symptom onset, M (SD) | 67.1 (8.9) | 63.7 (7.4) | 0.24 |
| Age of diagnosis, M (SD) | 69.2 (8.0) | 66.1 (6.6) | 0.24 |
| MCI duration, y, M (SD) | 1.9 (1.3) | 2.2 (1.6) | 0.80 |
| **Demographics** |  |  |  |
| Age, M (SD) | 71.3 (7.2) | 69.4 (7.4) | 0.44 |
| Education, y, M (SD) | 16.9 (2.4) | 16.2 (2.5) | 0.45 |
| Female, n (%) | 8 (53.3) | 4 (21.1) | 0.05 |
| White race, n (%) | 15 (100) | 18 (94.7) | 0.37 |
| Hispanic, n (%) | 2 (13.3) | 1 (5.3) | 0.41 |
| **Medical History** |  |  |  |
| BMI | 24.4 (4.3) | 25.9 (4.0) | 0.31 |
| HTN, n (%) | 6 (40.0) | 7 (36.8) | 0.85 |
| HLD, n (%) | 8 (53.3) | 8 (42.1) | 0.52 |
| Diabetes, n (%) | 1 (6.7) | 3 (15.8) | 0.41 |
| Atrial fibrillation | 1 (6.7) | 3 (15.8) | 0.41 |
| Stroke, n (%) | 0 (0.0) | 1 (5.3) | 0.37 |
| Autoimmune disease, n (%) | 0 (0.0) | 0 (0.0) | N/A |
| Lifetime depression | 2 (13.3) | 5 (26.3) | 0.35 |
| Lifetime anxiety | 3 (20.0) | 2 (10.5) | 0.44 |
| Weekly alcohol use |  |  |  |
| None | 6 (40.0) | 10 (52.3) |  |
| ≤ 7 | 8 (53.3) | 7 (36.8) |  |
| ≥ 8 | 1 (6.7) | 2 (10.5) |  |
| **Head Injury Exposure** |  |  |  |
| Played a contact sport | 2 (13.3) | 11 (57.9) | 0.01 |
| Single mTBI, n (%) |  | 5 (26.3) |  |
| Multiple mTBIs, n (%) |  | 14 (73.7) |  |
| Injury with LOC, n (%) |  | 15 (78.9) |  |
| mTBI caused by sport, n (%) |  | 9 (47.4) |  |
| mTBI caused by fall, n (%) |  | 9 (47.4) |  |
| mTBI caused by object, n (%) |  | 6 (31.6) |  |
| mTBI caused by MVC, n (%) |  | 2 (10.5) |  |
| Last mTBI, y, M (SD) |  | 39.1 (22.9) |  |

*Abbreviations: BMI = body mass index ; HTN = hypertension; HLD = hyperlipidemia; MVC = motor vehicle crash. N/A = not able to be analyzed statistically. Autoimmune disease was characterized by lifetime presence of multiple sclerosis, systemic lupus erythematosus, sarcoidosis, Lyme disease, autoimmune encephalitis, or central nervous system vasculitis.*

**Table 2.** Neuropsychological Results Between Groups.

|  |  |  |  |  |
|---|---|---|---|---|
| **Premorbid Cognition** | 62.6 (5.1) | 62.3 (4.0) | 0.88 | 0.06 |
| **Attention/Processing Speed** |  |  |  |  |
| WAIS-R Coding | 35.4 (8.3) | 37.1 (7.3) | 0.56 | -0.22 |
| WAIS-R Digit Span | 46.4 (9.8) | 47.8 (6.9) | 0.64 | -0.17 |
| DKEFS C-W Word Reading | 32.8 (11.5) | 35.2 (13.6) | 0.61 | -0.19 |
| DKEFS C-W Color Naming | 34.5 (9.4) | 35.3 (10.0) | 0.81 | -0.09 |
| Trail Making A | 45.1 (8.5) | 45.6 (11.0) | 0.89 | -0.05 |
| **Executive Functioning** |  |  |  |  |
| DKEFS Tower | 48.2 (11.0) | 48.1 (9.7) | 0.97 | 0.01 |
| DKEFS Design Fluency | 45.5 (14.8) | 48.1 (12.5) | 0.60 | -0.19 |
| DKEFS C-W Inhibition | 30.3 (18.8) | 33.6 (21.4) | 0.66 | -0.16 |
| Trail Making B | 38.4 (14.4) | 44.6 (14.6) | 0.25 | -0.43 |
| **Visuospatial** |  |  |  |  |
| WAIS-R Block Design | 40.1 (6.5) | 43.8 (10.4) | 0.27 | -0.41 |
| **Language** |  |  |  |  |
| BNT | 47.2 (9.7) | 50.1 (12.5) | 0.49 | -0.25 |
| Phonemic Fluency | 48.3 (13.0) | 46.4 (9.7) | 0.63 | 0.18 |
| Semantic Fluency | 40.8 (16.6) | 41.0 (12.6) | 0.97 | -0.01 |
| **Memory** |  |  |  |  |
| CVLT-II Total Learning | 36.3 (10.3) | 38.5 (9.7) | 0.53 | -0.23 |
| CVLT-II LDFR | 27.9 (10.5) | 29.5 (15.1) | 0.73 | -0.12 |
| CVLT-II LDCR | 30.7 (16.4) | 29.5 (16.2) | 0.83 | 0.08 |
| WMS-R LM-I | 38.5 (9.1) | 38.6 (8.3) | 0.98 | -0.01 |
| WMS-R LM-II | 38.5 (7.8) | 39.0 (9.9) | 0.87 | -0.06 |
| WMS-R VR-I | 49.5 (12.0) | 55.7 (13.7) | 0.21 | -0.48 |
| WMS-R VR-II | 39.3 (10.0) | 42.9 (16.7) | 0.49 | -0.26 |
| **Depressive symptoms** |  |  |  |  |
| GDS | 5.5 (3.6) | 5.8 (3.9) | 0.81 |  |

*Abbreviations: Data are mean (SD). Values represent T-scores. Abbreviations: WAIS-R = Wechsler Adult Intelligence Scale-Revised; D-KEFS = Delis-Kaplan Executive Function System; DF = Design Fluency; C-W = Color-Word; BNT = Boston Naming Test; CVLT-II = California Verbal Learning Test-Second Edition; LDFR = Long-Delay Free Recall; LDCR = Long-Delay Cued Recall; WMS-R = Wechsler Memory Scale-Revised; LM = Logical Memory; VR = Visual Reproduction; I = Immediate Recall; II = Delayed Recall.*

### Targeted protein panel

A panel of proteins was selected for measurement on a single-molecule enzyme-linked immunoarray (SIMOA) HD-1 Analyzer (Quanterix, Lexington, MA). Targeted proteins included amyloid beta 40 (Aβ_40_), amyloid beta 42 (Aβ_42_), phosphorylated tau 181 (Ptau181), phosphorylated tau 231 (Ptau231), total tau (N-terminal to mid-domain), neurofilament light (NFL), glial fibrillary acidic protein (GFAP), and soluble triggering receptor expressed on myeloid cells 2 (sTREM2). These were selected as the primary outcomes of interest based on the Aβ_42_/Aβ_40_ ratio, Ptau181, and total tau being the core CSF Alzheimer’s biomarkers,^21^ and prior work demonstrating that the other markers increased early in the course of both TBI and neurodegenerative disorders, reflecting neuronal, axonal, astroglial, and synaptic damage.^22–24^ Concentrations of Aβ_42_/Aβ_40_, Ptau181, Ptau231, total tau, NFL, GFAP, and sTREM2 measured through SIMOA were not significantly different between the group with a history of mTBI and the comparison group (*p’s* = 0.11-0.99; Figure 1). The abundance and effect sizes for each specific protein are presented in Tables S1 and S2. Excluding participants with past exposure to repeated head impacts in the control group who did not meet VA/DOD criteria (mTBI- n=2) produced similar results. Also, results were unchanged after removing all participants with repeated head impact exposure from both mTBI- and mTBI+ groups (Table S3).

**Figure 1.**
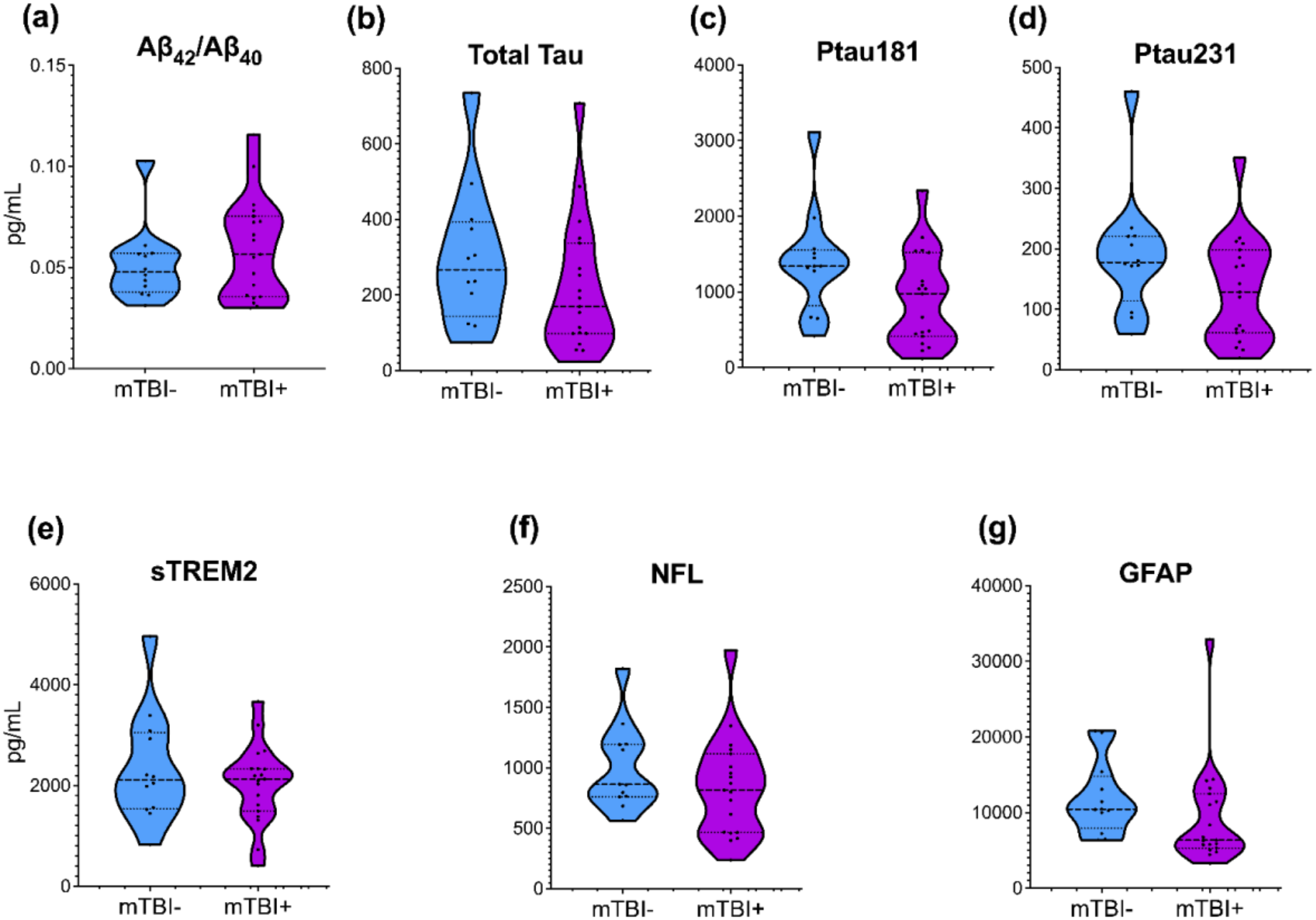
CSF targeted assay concentrations (raw values) of conventional neurodegenerative markers. No protein marker significantly differed (p = 0.11-0.99) between the groups. (a) Aβ42/40 = amyloid-β 42/40 ratio; (c) p-tau181 = phosphorylated tau at threonine 181; (d) p-tau231 = phosphorylated tau at threonine 231; (e) sTREM2 = soluble triggering receptor expressed on myeloid cells 2; (f) NfL = neurofilament light chain; (g) GFAP = glial fibrillary acidic protein.

### Unbiased proteomics as an exploratory method

Proteomic profiling was performed to explore nontraditional markers and generate hypotheses about potential biological processes that may be altered in individuals with a remote mTBI. There were 2,338 proteins identified, and given sample sizes limited observing statistical significance in this exploratory approach, results are first presented without a correction for multiple comparisons. Higher HLA-C abundance was associated with greater odds of a history of mTBI (OR = 3.25, *p* = 0.022). HLA-C is a highly polymorphic MHC class I cell membrane glycoprotein that plays a critical role in immune surveillance and regulation. The other seven proteins showed associations in the opposite direction: PZP (OR = 0.38, *p* = 0.018), RARRES1 (OR = 0.072, *p* = 0.026), CELSR3 (OR = 0.27, *p* = 0.032), MST1 (OR = 0.29, *p* = 0.041), SERPINC1 (OR = 0.22, *p* = 0.041), ITIH2 (OR = 0.34, *p* = 0.046), and EFNA2 (OR = 0.27, *p* = 0.049). These were associated with significantly lower abundance in participants with a history of mTBI compared to those without (Figure 2). Repeating the analyses after excluding all participants with repeated head impact exposure (from mTBI- and mTBI+ groups) showed the directions of associations for these 8 proteins were unchanged between the groups (Table S4). To investigate the potential biological links of these 8 proteins, an over-representation analysis (ORA) was performed, and no KEGG pathway met the FDR threshold of 0.05 (Table S5). In a separate gene set enrichment analysis (GSEA), we ranked all 2,338 tested proteins by their association with mTBI history. Two KEGG pathways met the FDR threshold (Table S6). Proteins in the complement and coagulation cascades pathway were enriched, showing lower relative abundance in the mTBI+ group (normalized enrichment score [NES] = −2.87, q = 2.7 × 10^−9^). Axon guidance proteins were enriched in the opposite direction, toward higher relative abundance in the mTBI+ group (NES = 1.74, q = 0.013).

**Figure 2.**
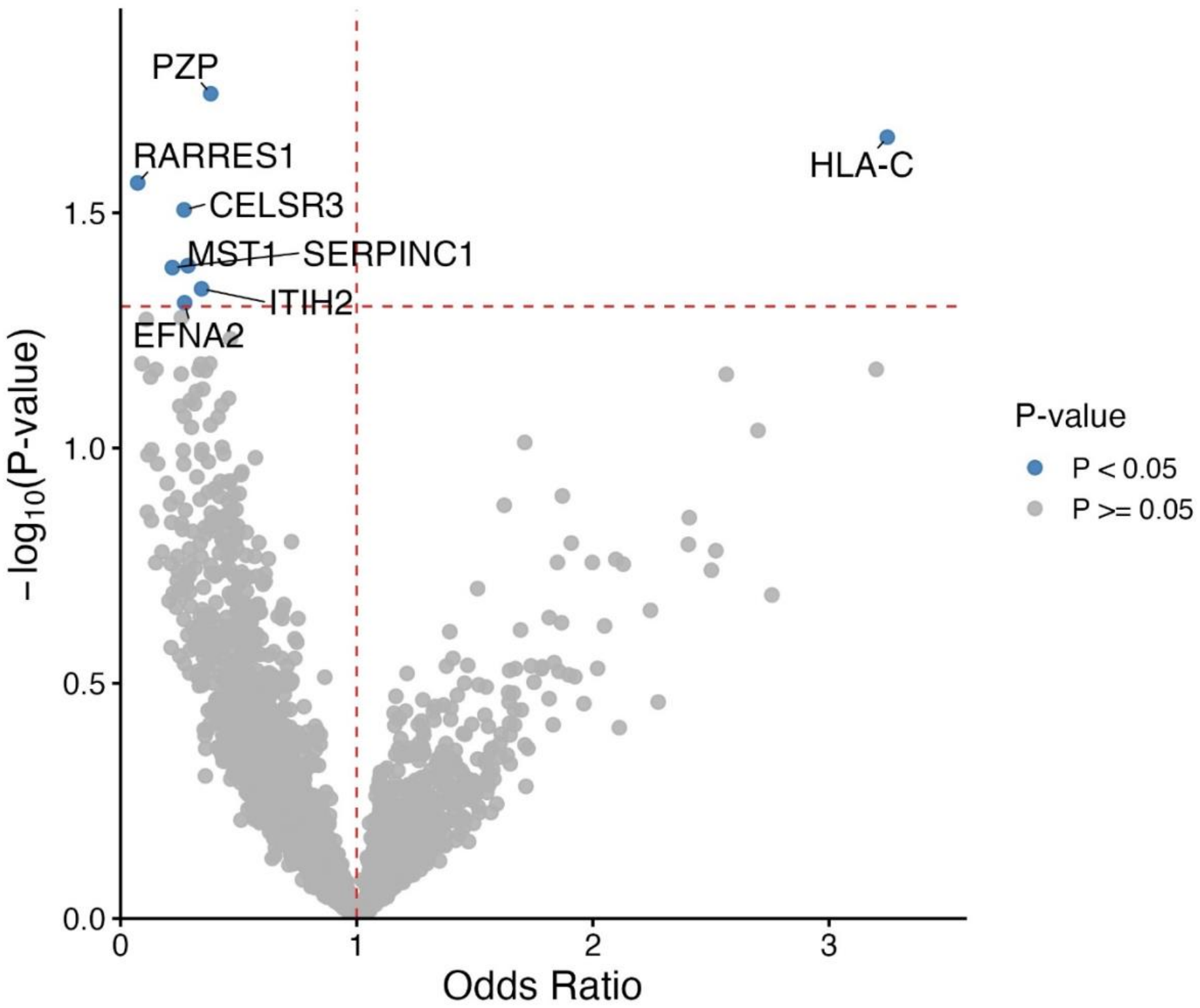
Volcano plot of logistic regression results for 2,338 proteins analyzed from proteomic profiling. HLA-C (OR = 3.25, p = 0.022) was the only protein significantly more abundant in the mTBI+ group. Conversely, seven proteins showed significantly lower abundance in participants with a history of mTBI, including PZP (OR = 0.38, p = 0.018), RARRES1 (OR = 0.072, p = 0.026), CELSR3 (OR = 0.27, p = 0.032), MST1 (OR = 0.29, p = 0.041), SERPINC1 (OR = 0.22, p = 0.041), ITIH2 (OR = 0.34, p = 0.046), and EFNA2 (OR = 0.27, p = 0.049).

To further explore the functional organization of the proteome and examine potentially subtle coordinated changes, a Weighted Gene Co-expression Network Analysis (WGCNA) was performed on the protein dataset. This network-based analysis offers insights into plausible biological differences that may not emerge from focusing on the function of any single protein. WGCNA clusters data into modules of co-expressed proteins that change as part of a coordinated network and there were 23 distinct co-expression modules identified. Of the 23 modules, 1 showed a modest association with history of mTBI. This module contained 47 proteins, including 7 hub proteins: RARRES1, UQCR10, F7, CST4, PZP, SOD3, and FCGBP (Table S7). Notably, 2 hub proteins, PZP and RARRES1, also showed modest associations in the individual-protein analysis. In the enrichment analysis of the 47 module proteins, cAMP signaling had the smallest *p*-value (p = 0.00019). Chemokine signaling and several synaptic pathways also had *p*-values below 0.05 (Table S8), but no module–trait association or pathway in the module enrichment analysis met the FDR threshold.

## Discussion

mTBI is among the most prevalent neurologic disorders, yet whether it has downstream consequences to contribute to later cognitive decline has been challenging to elucidate. Current large-scale neurodegenerative databases and biorepositories generally lack information on mTBI, hindering thorough investigation of such outcomes.^25^ Within these, mTBI has been limited to injuries causing LOC, which generally accounts for <5% of all mTBIs,^26^ or ambiguous criteria in which the classification is unclear. Our study sought to provide new insights by deriving CSF from well-matched, thoroughly characterized, aMCI groups with and without a history of mTBI. To our knowledge, it is the only study to explore targeted and unbiased biomarker methods to investigate whether remote mTBI may be associated with altered brain-based processes at the MCI stage. With none of the conventional neurodegenerative markers being significantly different between groups as the primary outcomes of interest, remote mTBI was not overtly associated with greater amyloid formation, tau-related tangle formation, or cellular damage involving neurons, microglia, or astrocytes. This differs from a prior study of ours, where we detected higher CSF-derived tau pathology (Ptau181 and t-tau) in a small mTBI+ group having Alzheimer’s dementia (n=10) relative to a matched mTBI- group (n=20).^27^ However, a non-association between mTBI and CSF-derived neurodegenerative markers mirrors findings from a larger study in Amsterdam among those broadly having cognitive impairment (n=220),^28^ though the criteria for mTBI were unclear, making it difficult to draw any clear conclusion about mTBI. As it stands, remote mTBI may not be associated with alterations of conventional markers of neurodegeneration when evaluated in CSF. Thus, remote mTBI might not be linked to an accumulation of neurodegenerative pathology downstream from injury to be related to cognitive decline later-in-life.

It is important to consider that CSF is comprised of soluble proteins, and although several serve as core markers of Alzheimer’s disease, it is one-dimensional in capturing neurodegenerative pathophysiology when using targeted assays. CSF proteins such as Aβ_42_/Aβ_40_ and Ptau181 provide an overall net index of pathology according to the rates of production and clearance at a specific time.^29^ CSF-based assays do not capture cumulative or topographic information about where pathophysiological changes arise in the brain, unlike amyloid and tau PET.^29^ One possibility is that PET-based measurement of neurodegenerative changes might have shown differences between our mTBI+/- groups, despite CSF measurements being similar. With preliminary work indicating higher PET amyloid and tau deposition in frontal and temporal cortical regions for those having cognitive impairment and a history of TBI,^16,17^ future research will need to investigate the topographical map of neurodegenerative pathophysiology between mTBI+/- groups to generate more robust and clear insights about any pathophysiological changes that may be related to mTBI. The advantage of CSF is that samples can be subjected to high-throughput techniques such as proteomic profiling, offering a data-driven approach to interrogate diverse biological processes in the brain. This “liquid biopsy” enables biological pathways to be explored, which can generate preliminary hypotheses about processes that might link mTBI as a risk factor for cognitive decline in need of investigation in future research.

As an exploratory screening approach, proteomic profiling identified multiple CSF proteins that may be associated with differences between mTBI+/- groups. HLA-C was the only protein that showed a higher abundance within the mTBI+ group compared to mTBI- participants, while several other proteins showed lower abundance when uncorrected for multiple comparisons. HLA-C is expressed by Natural Killer cells and particular alleles are expressed by T cells. In Natural Killer cells, HLA-C expression regulates cytotoxic activity against pathogens and other insults.^30,31^ Moreover, HLA-C is a major driver of an early inflammatory response in a mouse model of Alzheimer’s disease.^32^ In humans, a small autopsy study found increased HLA-C exclusively in persons having high stage chronic traumatic encephalopathy, and not those with Alzheimer’s disease or cognitively healthy persons.^33^ Chronic traumatic encephalopathy is a tauopathy similar to Alzheimer’s disease, and is identified more often in aging athletes exposed to repetitive head impacts and mTBI than in the general population.^34^ Nevertheless, it is possible the association with HLA-C observed in this exploratory study may have occurred by chance as the finding did not remain after applying a correction for multiple comparisons. Also, HLA-C is associated with the immune response to viral pathogens, such as human immunodeficiency virus and COVID-19.^35, 36^ It is important to recognize that any markers identified in this study will require downstream mechanistic evaluation in appropriate model systems. Further work will thus be essential to explore if HLA-C may influence the immune response to brain insults, such as mTBI, and if it might be associated with adverse effects acutely or downstream from injury to represent a risk-related marker.

While the proteomic findings should be considered hypothesis-generating, their potential relevance can be evaluated in the context of findings from independent CSF proteomic studies. Multiple CSF proteomic studies in Alzheimer’s disease have been completed, with one recent study deriving 3 biological subtypes from over 400 amyloid positive participants – with innate immune activation being a defining pathway for one of the subtypes.^37^ When cross-referencing the preliminary single proteins identified in the uncorrected analyses of our study with those mapped to the innate immunity subtype, 3 of 8 proteins overlapped and showed the same association. These included associations with higher abundance of HLA-C and lower abundances for both MST1 and SERPINC1. Our GSEA also indicated that proteins in the complement and coagulation cascades pathway trended toward lower relative abundance in aMCI participants with a remote mTBI. Lower CSF levels of several complement proteins have previously been associated with cognitive decline and greater regional brain atrophy in individuals with MCI.^38^ A lower abundance of proteins involved in the complement and coagulation cascades has been thought to reflect dysregulated inflammatory and immune processes, not necessarily reduced inflammatory activity. Complement signaling has both protective and detrimental effects in the central nervous system (CNS), and lower abundance of complement-related proteins does not inherently implicate reduced neuroimmune activity, but instead potential alterations in complement activation, utilization, or regulatory processes.^53^ Given the involvement of the complement system in innate immunity and Alzheimer’s disease pathophysiology,^39^ these observations raise the possibility that remote mTBI may be associated with alterations in neuroimmune-related processes. However, the extent to which these findings reflect differences in immune activity, blood–CSF barrier permeability, or simply group differences pertaining to Alzheimer’s disease composition remains uncertain.

A network-based analysis can offer unique insights into biological differences that may not emerge from focusing on the function of any single protein. This is because it clusters data into modules of co-expressed proteins considered biologically meaningful, generating systems-level insight about which proteins change together as part of a coordinated biological network based on some factor, such as remote mTBI. Only 1 network module was potentially associated with differences in mTBI+ versus mTBI- groups in the uncorrected analyses. cAMP signaling was the biological system mapped to the module, which is a key pathway for multiple functions, including synaptic plasticity, gene transcription, and cellular metabolism.^38–40^ Among its many functions, cAMP signaling modulates the formation of long-term memories and endothelial cells that maintain blood-brain barrier integrity, and some work even suggests it is involved in clearing phosphorylated tau proteins.^41^ Notably, with the cAMP cascade being involved in blood-brain barrier integrity, alteration of its signaling could disrupt the barrier, enabling neurotoxic molecules and pro-inflammatory cell types to infiltrate the brain. This has been shown to incite neuroinflammation and an immunological response within a variety of conditions, including acute mTBI as well as neurodegenerative diseases.^40, 42,43^ Theoretically, mTBI may be linked to immunological dysregulation and perturbation of the cAMP signaling cascades to predispose some individuals to develop cognitive decline. This notion is based on an exploratory technique used in a small clinically-characterized sample though, and should only be viewed as a potential theoretical model. Carefully designed preclinical and clinical studies will be required to rigorously evaluate and establish if there are any mechanistic pathways through which mTBI might influence the emergence of a neurodegenerative disorder.

Assuming the preliminary hypotheses formed are valid, a key question involves how might pertubation of immunological and/or cAMP signaling cascades even develop. Pathophysiology of mTBI is comprised of rapid activation of innate immune cells (i.e., microglia).^44^ Mobilization of immune cells stimulate proinflammatory cytokines and anti-inflammatory molecules at the sites of injury for cellular recycling, repair, and protection.^44^ Endothelial cells can also be compromised in mTBI, leading to breakdown of the blood-brain barrier which allows pro-inflammatory cytokines and immune cells to infiltrate and incite neuroinflammation.^44,45^ While the timeline of mTBI pathophysiology within humans is unclear, biomarker studies suggest it likely resolves 3-12 months post-injury for most individuals.^46,47^ In Alzheimer’s disease, microglia, which are mediators of the innate immune response in the CNS, appear to be activated to protect against disease processes, though chronic activation is thought to transition to a proinflammatory state,^48^ damaging unhealthy as well as healthy cells. A prevailing theory is that an acquired condition may alter the immune memory system to modify its response to later insults such as neurodegenerative disease. Against this backdrop, it could be speculated that the immune processes triggered acutely in mTBI may, in some individuals, prime the immune memory system to defend against future brain insults. This might be associated with an altered immune response downstream from injury when a neurodegenerative disorder emerges, possibly creating a slightly divergent pathway towards the onset of cognitive decline. Direct mechanistic studies will need to interrogate immunological processes following mTBI to test such hypotheses.

The study has limitations beyond small sample sizes that should be considered. Although participants were well-characterized clinically, biomarker data were not available to biotype individuals as being positive/negative for Alzheimer’s disease, so the proportion in each group with evidence of underlying Alzheimer’s pathology is unknown. As such, the possibility that findings may have been impacted by Alzheimer’s disease status being higher/lower in either mTBI group cannot be excluded. Moreover, apolipoprotein E ɛ4 was unable to be genotyped, which could have influenced detection of possible biomarker differences between the groups (targeted assays and proteomics). Lastly, as with many aging/dementia registries, self- and informant-report approaches to collecting mTBI information allows the potential for recall bias.

Current data indicate conventional CSF-based neurodegenerative markers at the aMCI stage were unrelated to remote mTBI. Proteomic profiling as an exploratory approach screened many proteins and generated possible associations between remote mTBI and axon guidance, immunological process, and cAMP signaling cascade. However, most associations did not survive statistical correction for multiple comparisons, aside from the enrichment analysis implicating potential dysregulation of axon guidance and/or a immunological process-complement and coagulation cascades. These intriguing findings represent a discovery-driven step to form preliminary hypotheses and further mechanistic research will be needed to test if these are valid pathways.

## Methods

This study recruited participants having a clinical diagnosis of aMCI with and without a history of mTBI (present = mTBI+; absent = mTBI-) from cognition specialty clinics at UT Southwestern Medical Center and Baylor AT&T Memory Center. Classification of aMCI was based on the latest National Institute on Aging and Alzheimer’s Association guidelines^49^ and involved the presence of a cognitive complaint, evidence of impairment in episodic memory, and everyday functioning being relatively intact. Individuals having an mTBI within the past 12 months were not enrolled to avoid potential effects from a recent injury. For inclusion, participants also had to be at least 55 years of age, a minimum of 12 years of education, English proficiency, and an absence of major neurologic syndromes *(e.g., brain tumor, stroke, moderate or severe TBI)*, significant cardiovascular conditions *(e.g., heart failure)*, moderate depressive symptoms *(Geriatric Depression Scale score > 14)*, and other psychiatric conditions *(e.g., bipolar disorder)*.

*The Ohio State University TBI Interview* is a reliable and valid interview that was modified for use in older adults to characterize a history of mTBI. Rather than asking about potential causes of injury to screen for possible TBI, we reordered and simplified the questions to begin with asking if there was ever a blow to the head that resulted in experiencing symptoms associated with TBI. Participants were first asked if they ever hit their head and had symptoms such as: loss of consciousness (LOC), feeling dazed/confused, headache, dizziness, balance problems, vision changes, mood alteration, or cognitive difficulties. Those who endorsed symptoms were asked how many times in their life they experienced an injury producing the symptoms. Participants were asked follow-up questions to record the following information: 1) number of injuries with LOC, 2) duration of each injury with LOC (recorded as <5 mins, 6-29 mins, ≥30 mins) 3) number of injuries without LOC, 4) age of injury or last injury if multiple reported, 5) cause of injury(s), and 6) duration to full recovery for worst injury. Classification of prior mTBI was made using VA/DOD criteria^20^ according to whether there was at least one injury resulting in an alteration of mental state or brief LOC (< 30 mins) during a participant’s lifetime. Participants, regardless of mTBI status, were also surveyed for information about contact sports participation to capture their possible exposure to subclinical repeated head impacts.

Clinical data was collected through questionnaires and included: timing of memory decline symptoms, age of diagnosis, and medical co-morbidities (see Table 1). When possible, participants completed a single visit wherein neuropsychological assessment was administered prior to undergoing a lumbar puncture, though two separate visits were allowed to accomplish both procedures, if needed. The neuropsychological assessment was comprised of tests measuring premorbid cognitive functioning, episodic memory, language, attention, processing speed, executive function, visuospatial organization, and depressive symptoms (see Table 2 for list of measures). Standardized scores for neuropsychological measures were derived from published test manuals, and converted to T scores when needed for consistency across measures. The study was approved by the UT Southwestern Institutional Review Board (STU-2019-1331) and informed consent was obtained from all participants.

### CSF collection and processing

CSF was obtained through lumbar puncture in the L3/L4 or L4/L5 interspace by medical staff who perform the procedure as part of clinical practice. Collection was based on the Alzheimer’s Association guidelines,^21^ wherein the first 2 mL of CSF were discarded and 10-20 mLs of CSF were collected in a low-binding polypropylene tube. Sample processing was based on previous publications.^50,51^ In brief, the CSF was centrifuged at 394 x g for 10 minutes at 4°C to separate supernatant fluid from cells and other insoluble material. The supernatant fluid was aliquoted into polypropylene cryovials in 250 μL aliquots and stored at –80°C within 3 hours of collection. CSF specimens underwent zero freeze-thaw cycles prior to being assayed as a single batch.

### Targeted marker assays

For the targeted panel of proteins, CSF samples were diluted following SIMOA kit guidelines and analyzed in duplicate according to the manufacturer’s instructions for the Neurology 4-Plex E, Tau 2.0, and Advantage Plus (Ptau181, Ptau231, sTREM2) assays.

### Proteomic profiling

For proteomic analysis, the total unphosphorylated protein content was measured in additional CSF samples at the UT Southwestern Proteomics Core. Immunodepletion was first performed on specimens to increase the breadth of discovery using Thermo Scientific™ High-Select Protein Depletion Resin. This removes >95% of the 14 highly abundant proteins (e.g., albumin, fibrinogen, immunoglobulins) common in biofluids such as CSF that would be non-informative for identification of proteins that might differ in aMCI based on a history of mTBI and whose high abundance could mask the presence of lower abundant proteins that may be of interest. Samples underwent trypsin digestion following cysteine reduction and alkylation and were divided into 2 equal batches (17 samples each plus 1 pooled sample), with technicians blinded to participants’ mTBI history status. A pooled reference prepared from all 34 specimens was included in each TMT batch for cross-batch normalization. . Both batches were labeled with TMTpro18plex reagent (Thermo) and underwent high-pH fractionation with a Pierce High pH Reversed-Phase Fractionation Kit (Thermo) to generate 8 fractions (per each batch). Proteins were then identified and quantified within each batch through two separate runs (duplicate measurement) using an Orbitrap Eclipse LC-MS/MS system. For identification and quantification of proteins, Proteome Discoverer v.3.0 software (Thermo) was used. Protein abundances were imported into Perseus v2.0.9.0, and nonpositive abundance values were treated as missing. Of the 2,789 proteins quantified in at least 1 sample, 2,388 had valid abundance measurements in at least 50% of samples and were retained. Abundances were log2-transformed, and missing values were imputed from a downshifted normal distribution (width, 0.3 SD; downshift, 1.8 SD). Normalization was performed in two steps. First, total signals from the pooled reference channels were aligned across the two TMT batches, and the corresponding scaling factor was applied to the samples in each batch. Second, protein-specific scaling factors derived from the pooled reference channels were applied to align the abundance of each protein across batches.

### Statistical analysis

Clinical, medical, and sociodemographic information were compared between mTBI+ and mTBI- groups using chi-square and independent *t* tests where appropriate. Missing data for these background characteristics was 6.0% overall, with 1.8% missing data about timing of MCI and 9.7% missing neuropsychological performance data. For CSF-derived markers, logistic regression models were utilized to assess the association between a history of mTBI (mTBI+ vs mTBI-) and measured levels of each protein. Protein abundances (SIMOA and proteomics) were log2-transformed and entered as model predictors, adjusting for age and sex as covariates. For the targeted SIMOA markers and the proteins reaching nominal significance in the proteomic analysis, non-convergence and quasi-complete separation in the logistic regression models were screened, and linearity in the logit was assessed. Due to the exploratory nature of this study, statistical significance for identifying candidate proteins was set at a nominal p-value < 0.05 and uncorrected for multiple comparisons. We used WebGestalt (2024)^54^ to test for over-representation of KEGG pathways among proteins meeting the screening threshold, using the proteins tested in the individual-protein analysis as the background set. We separately performed GSEA with the fgsea R package^55^, ranking all tested proteins by the signed Wald z-statistic for protein abundance in the age- and sex-adjusted logistic regression models. Positive scores indicated higher relative abundance in the mTBI+ group, and negative scores indicated lower relative abundance. Furthermore, a Weighted Gene Co-expression Network Analysis (WGCNA)^52^ was conducted on the total protein dataset obtained from proteomic profiling to identify modules of co-expressed proteins. Module construction was unsupervised and did not use mTBI status or the individual-protein results as input. Each module was then tested for its association with mTBI status. To assess the robustness of the proteomic results, statistical significance was corrected for multiple comparisons using the False Discovery Rate correction method, applied separately across the 2,338 individual-protein tests, across pathways within each enrichment analysis, and across the 23 WGCNA module–trait tests. All analyses were performed using R 4.2.2.

## Data availability

Pseudonymized item-level clinical information and biomarker data can be shared with qualified academic researchers after a request for purposes consistent with the original consent. A data transfer agreement must be established with the University of Texas Southwestern Medical Center to share the data. The agreement will include terms of how data are stored, protected and accessed, and define what the receiver can or cannot do. This is in place to ensure anonymity of the participants, who have not consented to open sharing of their information, and to ensure that all data analyses are restricted to the ones agreed by the study participants and the UT Southwestern Medical Center Ethical Review Authority.

## Acknowledgements

We thank Brandee McKinney, MS for her assistance in conducting this study through double-checking the scoring and entry of cognitive test data. We also thank Joe Otto, PhD in the Proteomics Core at UT Southwestern for conducting the proteomic analysis, generating the dataset, and providing instrumental guidance regarding the procedures. This study was made possible by grants from the Alzheimer’s Association [2019-AARG643558] and the Texas Alzheimer’s Research and Care Consortium. The work in this manuscript was also developed under the support of a grant from the National Institute on Aging [1K23AG075261-01A1].

## Author contributions

Christian LoBue: Conceptualization, Writing – original draft, Writing – review & editing, Visualization, Supervision, Funding acquisition, Investigation.

Barbara Stopschinski: Writing – review & editing, Supervision, Investigation.

Andrew Lemoff: Writing – review & editing, Supervision, Investigation.

Peter Douglas: Writing – review & editing.

Tiffany Grezmak: Writing – original draft, Visualization, Investigation.

Stephanie Neaves: Writing – original draft.

Nancy Monson: Writing – review & editing, Supervision, Investigation.

John Hart Jr: Writing – review & editing.

Munro Cullum: Writing – review & editing.

Hsueh-Sheng Chiang: Writing – review & editing.

Doug Galasko: Conceptualization, Writing – review & editing, Supervision.

Chris Giza: Conceptualization, Writing – review & editing, Supervision.

Peifeng Ruan: Conceptualization, Writing – original draft, Writing – review & editing, Visualization, Supervision, Funding acquisition, Investigation.

