## Supplemental Material for "Remote Mild Traumatic Brain Injury and Preliminary Findings of Neurodegenerative Biomarkers and Proteomics in MCI"

**Supplemental Materials**

**1.**	**Table S1. Raw SIMOA concentrations between groups and logistic**	**regression results**

**2.**	**Table S2. Raw SIMOA concentrations between groups and general linear**	**model results**

**3.**	**Table S3. Raw SIMOA concentrations between groups excluding those with**	**repeated head impact exposure**

**4.**	**Table S4. Proteomic results of individual proteins between groups**	**excluding those with repeated head impact exposure**

**5.**	**Table S5. KEGG over-representation enrichment results for 8** **proteins**

**6.**	**Table S6. KEGG gene set enrichment analysis (GSEA) results (q < 0 .05)**

**7.**	**Table S7.** **WGCNA module genes**

**8.**	**Table S8. KEGG enrichment results for module genes**

| **Table S1.** Raw SIMOA Concentrations Between Groups and Logistic Regression Results | | | | |
| --- | --- | --- | --- | --- |
|  | **mTBI-** | **mTBI+** | ***P* value*** | **OR*** |
| Aβ₄₂/Aβ₄₀ ratio | 0.055 (0.020) | 0.059 (0.025) | 0.99 | 1.00 |
| Ptau181 | 1254.93 (687.79) | 913.42 (613.27) | 0.11 | 0.49 |
| Ptau231 | 176.67 (97.70) | 132.12 (86.40) | 0.13 | 0.50 |
| t-tau | 277.72 (177.50) | 217.93 (175.27) | 0.34 | 0.70 |
| sTREM2 | 2136.43 (1090.76) | 2031.49 (779.74) | 0.70 | 1.28 |
| NFL | 896.03 (384.16) | 839.20 (415.62) | 0.32 | 0.49 |
| GFAP | 10645.33 (5060.50) | 9362.32 (6736.20) | 0.36 | 0.61 |
| ***Results from logistic regression models using log2-transformed protein abundances as predictors, adjusting for age and sex as covariates. *Abbreviations:* Aβ42, amyloid-β 42; Aβ40, amyloid-β 40; p-tau181, phosphorylated tau at threonine 181; p-tau231, phosphorylated tau at threonine 231; t-tau, total tau; NfL, neurofilament light chain; GFAP, glial fibrillary acidic protein; sTREM2, soluble triggering receptor expressed on myeloid cells 2. | | | | |

| **Table S2.** Raw SIMOA Concentrations Between Groups and General Linear Model Results | | | | |
| --- | --- | --- | --- | --- |
|  | **mTBI-** | **mTBI+** | ***P* value*** | **Partial η²** |
| Aβ₄₂/Aβ₄₀ ratio | 0.055 (0.020) | 0.059 (0.025) | 0.99 | <0.001 |
| Ptau181 | 1254.93 (687.79) | 913.42 (613.27) | 0.12 | 0.079 |
| Ptau231 | 176.67 (97.70) | 132.12 (86.40) | 0.14 | 0.070 |
| t-tau | 277.72 (177.50) | 217.93 (175.27) | 0.38 | 0.026 |
| sTREM2 | 2136.43 (1090.76) | 2031.49 (779.74) | 0.71 | 0.005 |
| NFL | 896.03 (384.16) | 839.20 (415.62) | 0.36 | 0.028 |
| GFAP | 10645.33 (5060.50) | 9362.32 (6736.20) | 0.39 | 0.025 |
| ***Results from ANCOVA using log2-transformed protein abundances, adjusting for age and sex as covariates. *Abbreviations:* Aβ42, amyloid-β 42; Aβ40, amyloid-β 40; p-tau181, phosphorylated tau at threonine 181; p-tau231, phosphorylated tau at threonine 231; t-tau, total tau; NfL, neurofilament light chain; GFAP, glial fibrillary acidic protein; sTREM2, soluble triggering receptor expressed on myeloid cells 2. | | | | |

| **Table S3.** Raw SIMOA Concentrations Between Groups Excluding Those with Repeated Head Impact Exposure | | | | |
| --- | --- | --- | --- | --- |
|  | **mTBI-**  **n = 12** | **mTBI+**  **n = 8** | ***P* value*** | **Partial η²** |
| Aβ₄₂/Aβ₄₀ ratio | 0.053 (0.017) | 0.048 (0.016) | 0.84 | 0.003 |
| Ptau181 | 1123.17 (479.30) | 1152.25 (685.08) | 0.56 | 0.022 |
| Ptau231 | 157.43 (61.26) | 173.67 (99.73) | 0.74 | 0.007 |
| t-tau | 254.25 (129.13) | 291.66 (217.26) | 0.95 | <0.001 |
| sTREM2 | 2060.80 (770.80) | 2478.00 (666.72) | 0.28 | 0.074 |
| NFL | 886.03 (402.54) | 831.50 (302.42) | 0.21 | 0.095 |
| GFAP | 10503.33 (4466.52) | 10455.00 (3887.32) | 0.74 | 0.007 |
| ***Results from ANCOVA using log2-transformed protein abundances, adjusted for age and sex. Contact sports participation for classification of repeated head impact exposure was unknown for 1 participant in the mTBI- group. *Abbreviations:* Aβ42, amyloid-β 42; Aβ40, amyloid-β 40; p-tau181, phosphorylated tau at threonine 181; p-tau231, phosphorylated tau at threonine 231; t-tau, total tau; NfL, neurofilament light chain; GFAP, glial fibrillary acidic protein; sTREM2, soluble triggering receptor expressed on myeloid cells 2. | | | | |

**Table S4.** Proteomic Results of Individual Proteins Between Groups Excluding Those with Repeated Head Impact Exposure

|  | **mTBI-**  **n = 12** | **mTBI+**  **n = 8** | ***P* value*** | **Odds Ratio** |
| --- | --- | --- | --- | --- |
| HLA-C | 17.88 (0.56) | 18.52 (1.26) | 0.05 | 3.82 |
| RARRES1 | 12.80 (0.48) | 12.35 (0.40) | 0.10 | 0.05 |
| MST1 | 20.01 (0.40) | 19.75 (0.63) | 0.15 | 0.19 |
| ITIH2 | 24.29 (0.42) | 24.04 (0.88) | 0.29 | 0.41 |
| EFNA2 | 14.56 (0.60) | 14.20 (0.49) | 0.30 | 0.34 |
| CELSR3 | 14.34 (0.53) | 14.01 (0.82) | 0.34 | 0.47 |
| PZP | 19.63 (0.97) | 18.92 (1.31) | 0.42 | 0.59 |
| SERPINC1 | 26.99 (0.30) | 26.89 (0.61) | 0.54 | 0.51 |

*Results from logistic regression models using log2-transformed protein abundances as predictors, adjusting for age and sex as covariates.

**Table S5.** KEGG Over-Representation Analysis of 8 Proteins Modestly Associated with mTBI

| **KEGG Pathways** | **Enrichment Ratio** | ***P* value** | **FDR** |
| --- | --- | --- | --- |
| Autoimmune thyroid disease | 30.675 | 0.032 | 0.12 |
| Allograft rejection | 30.675 | 0.032 | 0.12 |
| Graft-versus-host disease | 30.675 | 0.032 | 0.12 |
| Type I diabetes mellitus | 21.911 | 0.045 | 0.12 |

*Over-representation analysis was performed using WebGestalt (2024) with the 8 proteins meeting the screening threshold (uncorrected p < 0.05) as the input set and all proteins tested in the individual-protein analysis as the background set. Only pathways with nominal p < 0.05 are shown. No pathway met the FDR threshold of 0.05.

**Table S6.** KEGG Pathways Identified by Gene Set Enrichment Analysis of the Full Proteomic Dataset (FDR < 0.05)

| KEGG pathway | NES* | P | FDR |
| --- | --- | --- | --- |
| Complement and coagulation | -2.87 | 3.4e-11 | 2.7e-09 |
| Axon guidance | +1.74 | 0.00031 | 0.013 |

* Gene set enrichment analysis (GSEA) was performed using the fgsea R package. All tested proteins were ranked by the signed Wald z-statistics from logistic regression models adjusted for age and sex. A positive NES indicates coordinated higher abundance in the mTBI+ group, and a negative NES indicates coordinated lower abundance.

**Table S7.** Proteins in the WGCNA Module Modestly Associated with Remote mTBI

**RARRES1, UQCR10, F7, CST4, PZP, SOD3, FCGBP**, PDXK, VIP, FGFBP2, HHIP, LAMA3, TMSB10, FXYD1, THBS3, ISM1, CYB5R2, GDF15, ANGPT1, ADCYAP1, BPGM, SMR3B, CST1, CCL15, KLK8, GNAI2, AQP1, PRSS1, CD177, LCN1, GNB2, ADAMDEC1, PIGR, ATP1A1, VNN, IGHM, PRAP1, IGHG4, CEL, ZNF33B, CHIT1, ECRG4, DCD, IGHG2, HP, F5, IGFBP7

The module contained 47 co-expressed proteins and showed a nominal association with mTBI history among the 23 modules identified by weighted gene co-expression network analysis (WGCNA). The association did not remain statistically significant after FDR correction across the 23 module–trait tests. The seven hub proteins are shown in bold.

**Table S8.** KEGG enrichment analysis results for module genes associated with remote mTBI

| **KEGG Pathways** | **Enrichment Ratio** | ***P* value** |
| --- | --- | --- |
| cAMP signaling pathway | 6.492 | 1.94E-04 |
| Renin secretion | 8.521 | 4.40E-03 |
| Circadian entrainment | 7.574 | 6.23E-03 |
| Chemokine signaling pathway | 6.817 | 8.45E-03 |
| Serotonergic synapse | 11.361 | 1.20E-02 |
| Pancreatic secretion | 5.928 | 1.26E-02 |
| Morphine addiction | 10.099 | 1.53E-02 |
| Salivary secretion | 5.453 | 1.58E-02 |
| Proximal tubule bicarbonate reclamation | 9.089 | 1.88E-02 |
| Amino sugar and nucleotide sugar metabolism | 8.263 | 2.27E-02 |
| Retrograde endocannabinoid signaling | 8.263 | 2.27E-02 |
| Cholinergic synapse | 8.263 | 2.27E-02 |
| Bile secretion | 6.991 | 3.13E-02 |
| GABAergic synapse | 6.059 | 4.11E-02 |
| Glutamatergic synapse | 5.681 | 4.63E-02 |
